# EEGpal: a new user-friendly graphical interface to batch EEG processing and analysis - Validation paper

**DOI:** 10.64898/2026.12.29.777264

**Authors:** Michael Mouthon, Tomas Ros, Selma Aybek, Michael De Pretto

## Abstract

The growing complexity of EEG analysis pipelines often limits reproducibility and accessibility, particularly for researchers without advanced programming skills. EEGpal is a new source-available MATLAB toolbox designed to facilitate transparent, standardized, and user-friendly analysis of EEG data from preprocessing to statistical inference. Built on top of established frameworks such as EEGLAB and Cartool, EEGpal provides an intuitive graphical interface that enables both novice and expert users to implement robust analysis pipelines without the need to write code. It enables the creation of batches for the automatic or semi-automatic processing of multiple participants.

The toolbox supports a full range of EEG processing steps, including filtering, artifact detection or correction tools, independent component analysis, interpolation and epoching. It further includes time-frequency analysis, automatic peaks detection, and statistics on tracks. Importantly, EEGpal emphasizes reproducibility by automatically generating traceable reports that document all parameters and analysis steps.

Using the ERP CORE face-perception dataset, EEGpal reproduced the expected N170 difference wave. A pipeline closely matching ERP CORE yielded comparable N170 amplitude and latency. These results support EEGpal as a reproducible GUI-based environment for common ERP preprocessing pipelines.

By bridging the gap between accessibility and methodological rigor, EEGpal aims to promote open and reproducible science in cognitive electrophysiology. The toolbox is freely available on GitHub (https://github.com/DePrettoM/EEGpal). It includes detailed PDF manuals and tutorial videos on YouTube to guide researchers in its use.

## Introduction

The electroencephalogram (EEG) is the most common neuroimaging technique. The equipment is relatively low-cost in comparison to other techniques and offers excellent temporal resolution (Michel & He, 2019). With a large scientific community, many solutions have been developed to process the data. For example, Cartool is a free open source software that runs on the Windows operating system (Brunet et al., 2011). It has a graphical interface and specializes in topographical and inverse solutions analysis, as well as having basic pre-processing tools. As an alternative, EEGLAB, a MATLAB toolbox, has developed a large community and is the most common cited tool in scientific publications (Delorme & Makeig, 2004). It includes state-of-the-art denoising algorithms and a variety of analysis solutions. However, its major drawback is its basic graphical user interface (GUI), which usually requires users to write MATLAB scripts to process dataset in batches. It is why we developed a new GUI to bring the best of these two solutions which allow focusing cognitive resources on the rationale of EEG processing rather than on the computational aspects.

Historically, EEGpal was thought of as a complement to Cartool with the aim of simplifying the processing of huge datasets. It has since evolved to offer additional processing options, especially borrowed to the EEGLAB community, and includes an innovative denoising module. Whereas some software and toolboxes try to impose their own standards (more or less voluntarily), the philosophy behind EEGpal is to leave the choices (and the responsibility) to the users. EEGpal provides flexible processing options explained with informative tooltips for quick decision making. Additionally, manuals further detail each parameter, what to be careful of and the idea behind each process. Video tutorials are available online for those who prefer oral presentation and demonstration.

EEGpal toolbox description and functionality can be found in the JOSS paper at the following location: XXXXX (coming soon). The purpose of this paper is to validate the EEGpal’s output by comparing them with Cartool and EEGLAB using a published evoked-related potential (ERP) dataset (Kappenman et al., 2021).

### Method/Validation

To validate EEGpal, we processed data of the open public database of ERP CORE and compare our results with those reported in the original paper (Kappenman et al., 2021). This dataset comprises EEG recordings from 40 participants who took part in various ERP paradigms, such as face perception, passive auditory oddball, simple visual search, word pair judgement, active visual oddball, and flanker. Data collection was approved by the Institutional Review Board at the University of California, Davis, and all participants provided informed consent. More details about the experimental population can be found in the original article (Kappenman et al., 2021). These data were acquired with a Biosemi Active-Two system (Biosemi, Amsterdam, Netherlands) at a sampling rate of 1024 Hz with 30 electrodes placed according to the international 10/20 system. The common mode sense (CMS) electrode was located at PO1, and the driven right leg (DRL) electrode was located at PO2. The dataset is organized according to BIDS standard (Pernet et al., 2019) and can be downloaded at the following address: https://doi.org/10.18115/D5JW4R, and the analysis script at https://github.com/lucklab/ERP_CORE.

In this article, we used only the data from the face perception paradigm. Participants were exposed to face, car, scrambled face or scrambled car images using the stimuli from (Rossion & Caharel, 2011). Images were presented during 300ms in a random order with an inter-stimulus-interval of 1100-1300ms with a fixation cross. Participants had to respond to each stimulus by pressing one of two buttons whether the stimulus was an object (either a face or a car) or a texture (either a scrambled face or a scrambled car). The experiment included 320 trials, with 80 trials for each stimulus type. These were divided into blocks of 40 trials. Comparing ERP associated with face perception and car perception is known to produce a negativity peak around 170 ms after stimulus onset, referred to as the N170 component (Bentin & Deouell, 2000; Rossion & Caharel, 2011). The original processing performed by Kappenman et al. (Kappenman et al., 2021), which is referred to as ERP CORE processing in this paper, was carried out with MATLAB scripts using the EEGLAB toolbox (version 13_4_4b, (Delorme & Makeig, 2004)) and ERPLAB toolbox (version 8.0;(Lopez-Calderon & Luck, 2014)).

#### Section 1: Compare the output of each module between EEGPal, EEGLAB and Cartool

To illustrate the capabilities of EEGpal, we compared the output of each processing module with the equivalent outputs for EEGLAB and Cartool software. This comparision was illutrated using data from a single participant in the ERP CORE database, over a limited number of electrodes and period. For this analysis, the data were used at their original sampling rate of 1024 Hz. For the *Filtering+* module of EEGpal, data were band-pass filtred between 0.1-40Hz (filter order = 8) with Signal processing option (*filtfit*) using a forward-backward Butterworth filter. Cartool used the same type of filter. In the case of EEGLAB, it uses a Finite Impulse Response filter (order = 33793 point) with the function *pop_eegfiltnew* (see Table 1 for comparison of the algorithms). To illustrate the artefact correction methods, we first showed the signal that has been corrected using independent component analysis (ICA). This was achieved by removing the compenent associated with the vertical eye blink using the *ICA* module of EEGpal and the EEGLAB GUI. Next, we used the Generalized Eigenvalue De-Artifacting (GEDAI) tool by interpolating the pre-computed leadfield matrix onto this electrode layout (Ros et al., 2025). The results obtained using the *GEDAI* module of EEGpal and the EEGLAB GUI were compared. Please note that the last two steps were not performed using Cartool software, since the GEDAI tool is not implemented in Cartool. In Figure 1, we illustrated the frontal electrode FP1 to demonstrate eye blink artefact correction. The next step was to interpolate the noisy PO3 electrode. For the EEGpal *interpolation* module, the default option was chosen which uses the script *interpolate_perrinX*.*m* written by Mike X Cohen (Cohen, 2014). For Cartool, the default recommended 3D Spine option was used. Finally, the EEGLAB GUI was used which called *pop_interp*.*m* function (see Table 2 for comparison of the algorithms). For the next step, we compared the output of *rereferencing* the signal to the average reference. Finally, we created an ERP file of face stimuli by averaging epochs (segments) with a duration of -200 to 800 ms around the events moved of 26ms (to take account the display of stimuli). Before performing the average, the baseline of each epoch was corrected by the mean -200 to 0 ms, and epochs with an absolute amplitude greater than 100 µV were rejected. All these steps were performed at once with the *Epoching* module of EEGpal, and the “EEG Averaging” tool of Cartool. For EEGLAB, these steps required to write a script using several functions (*pop_adjustevents, pop_epoch, pop_rmbase, pop_eegthresh, pop_rejepoch, mean*). In Figure 2D and E, we showed the noisy electrode PO3 to demonstrate the interpolation. Figures 1 and 2 showed the right parietal-occipital electrode (P08), which was the channel of interest for the N170 component. Note that the input signals for each software were the same at each step in order to produce comparable outputs. The input for filtering was the raw data; the input for ICA and GEDAI was the filtered signal produced by EEGpal; the input for interpolation was the ICA-cleaned signal produced by EEGpal; the input for referencing was the interpolated signal produced by EEGpal; and the input signal for epoching/averaging was the re-referenced signal produced by EEGpal. To test the similarity of the outputs, the correlation between EEGpal and others processing was studied over the entire length of the recording for the channels illustrated in Figures 1 and 2. Non-parametric Spearman’s rank correlation analyses were performed because EEG channel variables were not normally distributed. These results can be found in Table 3.

**Table 1:** Comparison of filtering algorithms. IIR=Infinite Impulse Response, FIR=Finite Impulse Response.

| Characteristics | EEGpal default | Cartool | EEGLAB |
|---|---|---|---|
| Function | *filtfit.m* (Signal processing toolbox) | Filters | *pop_eegfiltnew.m* |
| Bandpass frequency (Hz) | 0.1-40 | 0.1-40 | 0.1-40 |
| Filter family | IIR | IIR | FIR |
| Filter design | Butterworth | Butterworth | Windowed-sinc |
| Filter order | 8 | 8 | 33793 |
| Phase | Zero-phase | Zero-phase | Linear-phase |
| Filerting approach | Forward–backward | Forward–backward | Single-pass + group-delay compensation |

**Table 2:** Comparison of interpolation algorithms.

| Characteristics | EEGpal default | Cartool | EEGLAB |
|---|---|---|---|
| Function | *interpolate_perrinX.m* | Tracks Interpolation | *pop_interp.m* |
| Interpolation method | Perrin spherical spline | 3D spline (default recommended) | Perrin spherical spline |
| Spatial coordinates | XYZ, scaled by maximum radius | 3D electrode geometry | Spherical projection |
| Perrin parameter (m) | 2 | Not applicable | 4 |
| Legendre polynomial order (N) | 30 | Not applicable | 7 |
| Reconstruction | Matrix-based | 3D spline reconstruction | Matrix-based |

**Table 3:**
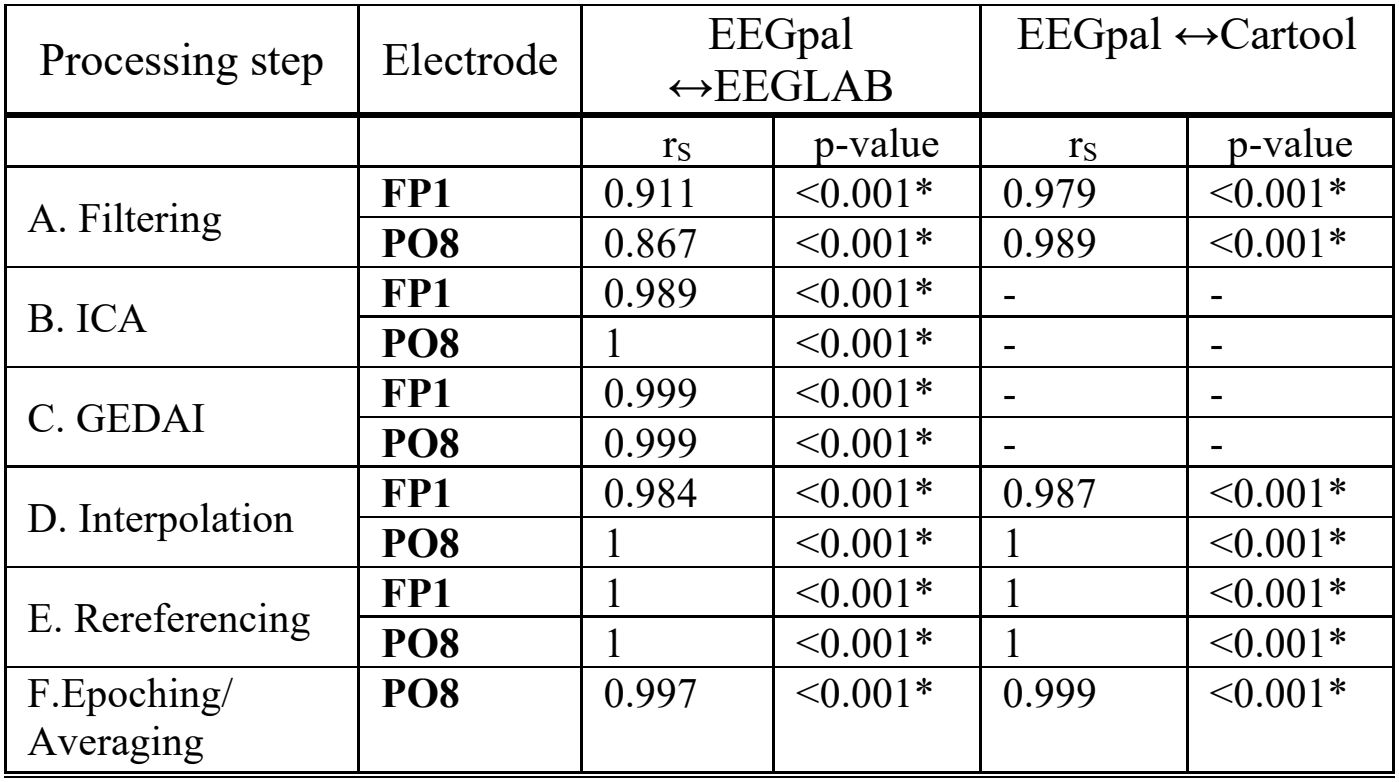
Spearman correlation between EEGpal output and outputs from EEGLAB or Cartool for each processing step. The statistics for A–E are computed over the full length of the recording (N = 542720), while the statistics for F are computed over the ERP (N = 1024). r_S_ = Spearman rho coefficient (range: -1 to 1). *Statistically significant differences (p < 0.05).

| Processing step | Electrode | EEGpal ↔EEGLAB |  | EEGpal ↔Cartool |  |
|  |  | r<sub>S</sub> | p-value | r<sub>S</sub> | p-value |
|---|---|---|---|---|---|
| A. Filtering | **FP1** | 0.911 | <0.001* | 0.979 | <0.001* |
|  | **PO8** | 0.867 | <0.001* | 0.989 | <0.001* |
| B. ICA | **FP1** | 0.989 | <0.001* | - | - |
|  | **PO8** | 1 | <0.001* | - | - |
| C. GEDAI | **FP1** | 0.999 | <0.001* | - | - |
|  | **PO8** | 0.999 | <0.001* | - | - |
| D. Interpolation | **FP1** | 0.984 | <0.001* | 0.987 | <0.001* |
|  | **PO8** | 1 | <0.001* | 1 | <0.001* |
| E. Rereferencing | **FP1** | 1 | <0.001* | 1 | <0.001* |
|  | **PO8** | 1 | <0.001* | 1 | <0.001* |
| F.Epoching/ Averaging | **PO8** | 0.997 | <0.001* | 0.999 | <0.001* |

**Figure 1.**
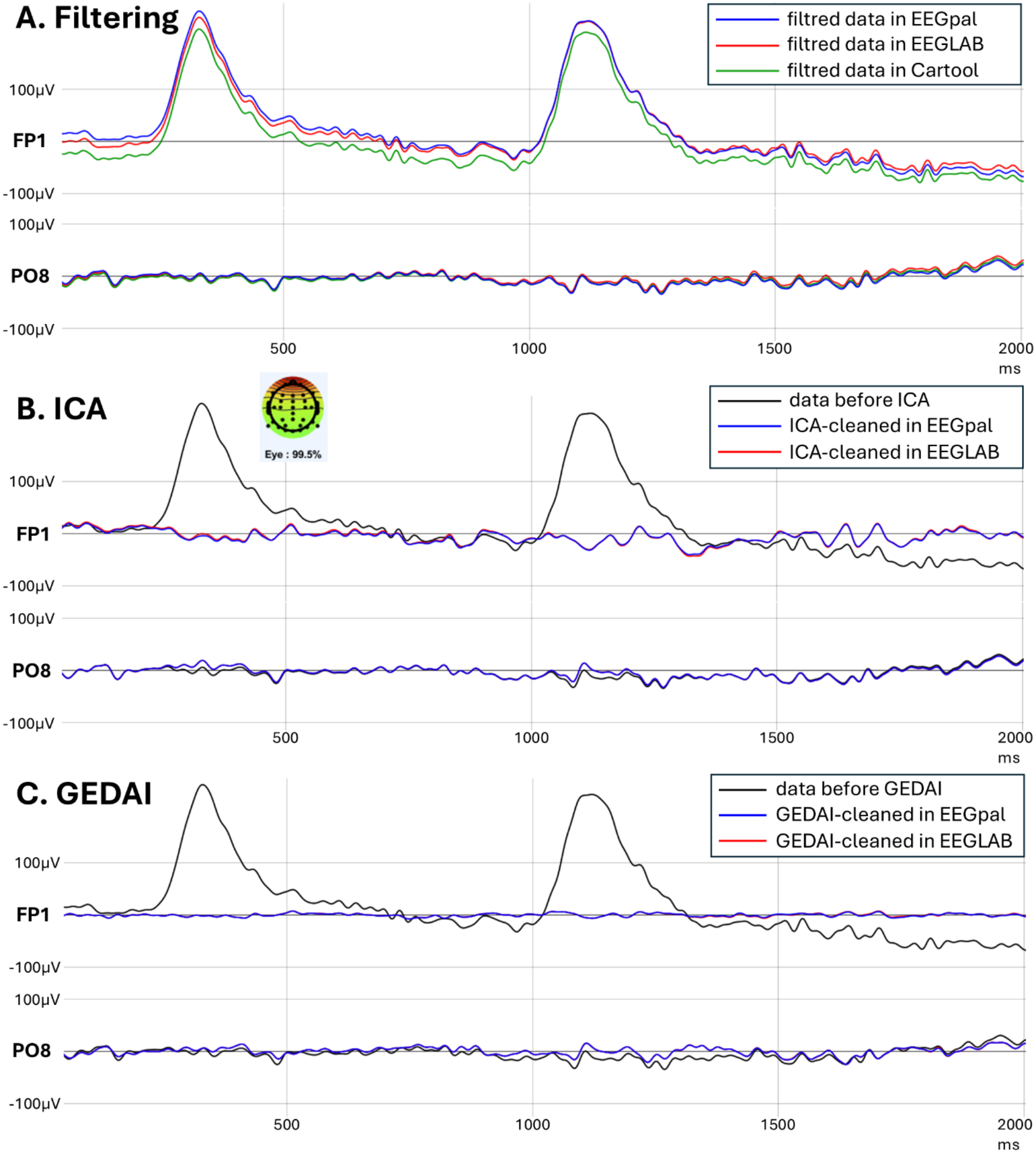
Comparison of the outputs for each step of processing. Black line = input data before processing, blue line = EEGpal output, red line = EEGLAB output, green line = Cartool output. **A. Filtering**: The three software outputs have similar traces, with a slight baseline shift difference for the FP1 electrode. The original data (black line) is not shown as the scales are too different. **B. ICA**: Similar output between EEGpal and EEGLAB GUIs (almost perfect overlap), which corrected successfully the two eye blinks. **C.GEDAI**: The same outputs are seen for EEGpal and EEGLAB (almost perfect overlay), which also corrected the blinks. The Cartool output (green line) is not shown for processes B and C, as these are not possible with it. Correlation values between outputs are provided in Table 3.

**Figure 2.**
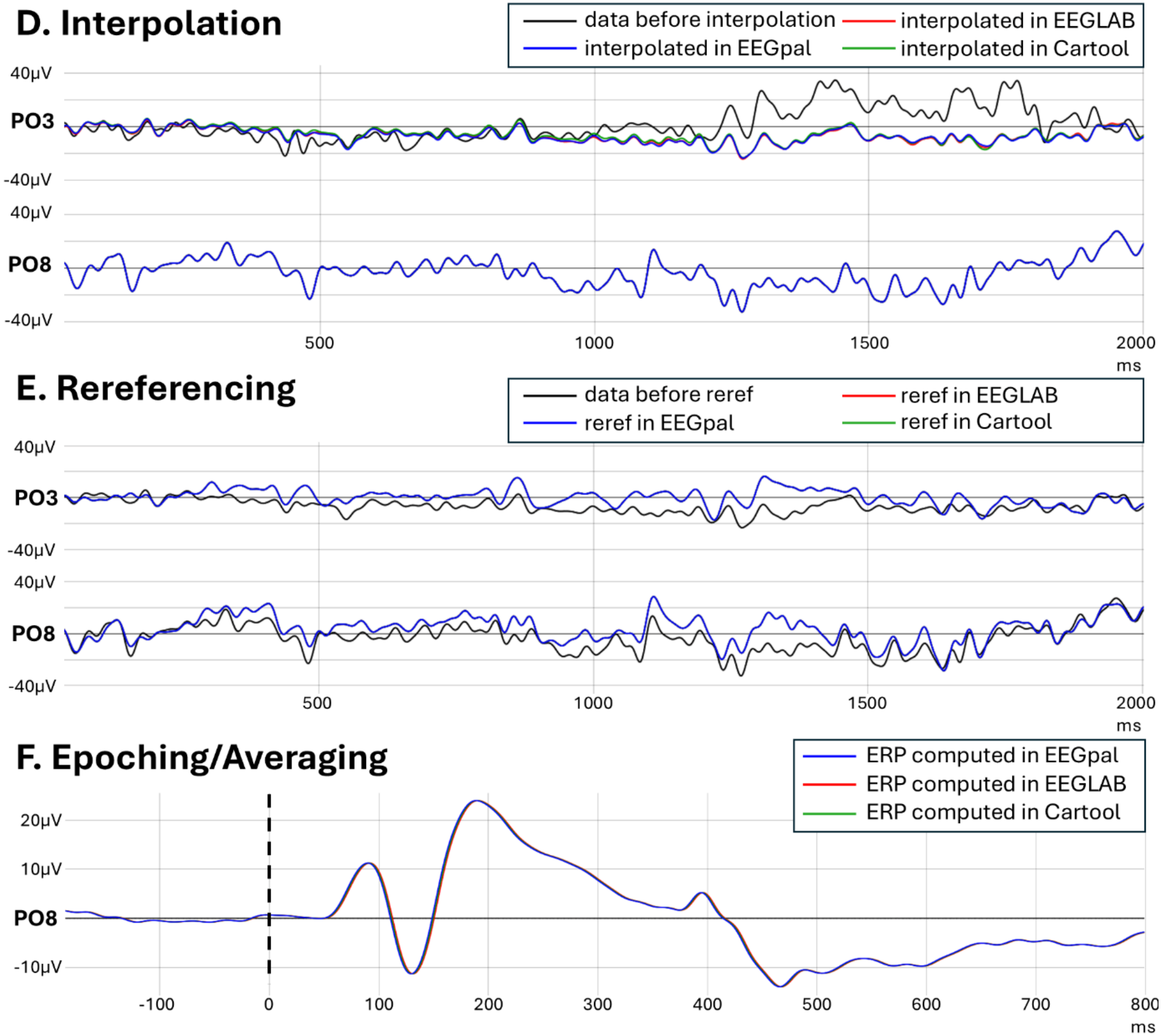
Comparison of the outputs for each step of processing. Black line = input data before processing, blue line = EEGpal output, red line = EEGLAB output, green line = Cartool output. **D. Interpolation**: There is a similar output between the three software outputs for the interpolated PO3 electrode, with almost perfect overlap. There is perfect overlap between the three software outputs and the original data for channel P08, which is not interpolated. **E. Rereferencing**: Perfect overlap between the three software outputs (identical results). **F. Epoching/Averaging**: The ERPs computed by each software are very similar, with almost perfect overlap. Correlation values between outputs are provided in Table 3.

#### Section 2: Validation of EEGpal though the mirroring of ERP CORE processing

In this paper, we used EEGpal to reproduce the processing pipeline used in ERP CORE paper, but with some small differences. After removing the Electro-occulogram electrodes thanks to the *Electrode Setting* tool, the data were re-referenced to the mean of electrodes P9 and P10 (located adjacent to the mastoids). Then, the *Filtering+* module was used to apply a high-pass filter at 0.1 Hz with the *pop_eegfiltnew* EEGLAB implementation and downsample to 256 Hz. Then, the experimental break periods were removed from the recordings using the *File Cut tool* based on markers that were placed manually at the start and end of the experimental blocks. The resulting signal was decomposed into independent components with ICA. With the help of the ICAlabel tool (Pion-Tonachini et al., 2019), components associated with vertical blinking and horizontal eye movement were visually identified and rejected (components labelled at > 90% *as eye*, with visual verification). Reconstructing the signal without them enabled the signal to be de-artifacted. All these steps were performed using the *ICA* module. The resulting signal was re-referenced to the average electrode via the *Re-referencing* module. The bad channels were then interpolated according to the list created by the ERP CORE authors after visual inspection (which is available on the repository), using the *Interpolation* module. Finally, the signal was exported into epochs of -200 to 800 ms around stimulus onset, with a baseline correction between -200 to 0 ms. The positions of the stimuli were adjusted by 26 ms to account for the monitor delay. Epochs with an absolute amplitude greater than 100 µV were rejected. Remaining epochs were averaged according to face and car stimulation (scrambled images were ignored), with only correct responses from participants, to create ERP files. Finally, these files were low pass filtered with a cutoff frequency of 20 Hz, following the approach of the ERP CORE pipeline (Kappenman et al., 2021). Note that filtering after averaging the data is usually not recommended (Keil et al., 2014; Widmann et al., 2015). It is better to apply a passband filter at an early stage of processing over a long-time segment.

#### Analysis

The purpose was to compare the processing done by (Kappenman et al., 2021), available for download at the following URL: https://files.osf.io/v1/resources/pfde9/providers/osfstorage/5f2479095f705a010e619b0a/?zip=, and processing done with EEGpal. To compare the results, car ERPs were subtracted from face ERPs in order to obtain the classical N170 components. Then the grand averages across participants were computed to enable visual comparison of the results on the electrode PO8 close to right occipital-temporal scalp site for N170 quantification in face-processing ERP studies. This region is considered to be the neural source of the N170 component (Gao et al., 2019; Rossion & Jacques, 2008). Two statistical tests were performed to compare the processing methods. First, paired T-tests were used to compare the trace of electrode PO8 at each time point between -200 and 800 ms. This was done to check whether different processing methods generate similar EEG results. We used a threshold of p = 0.05, corrected for multiple comparisons using the false discovery rate (FDR) algorithm. This analysis was carried out using Cartool (Brunet et al., 2011). Secondly, we compared the results of classical peak analysis on the N170 component to see if EEGpal preprocessing produced similar results than the original ERP CORE processing. The amplitude and position of the N170 negativity peak were automatically extracted from the PO8 electrode using the *Peak or Trace Export* module in EEGpal. The peak occurred between 85 and 175 ms, a range determined based on the grand average results. Amplitudes and latencies were compared using a non-parametric Wilcoxon rank test. Cartool was used to generate the figure presented in this article.

In addition, the quality of the processing methods was assessed with two additional tests. Firstly, we characterized the level of remaining noise after processing by computing the standard deviation (SD) over the baseline period (-200 to 0 ms) for each partcipant ERPs (face and car), as proposed in the reference paper (Kappenman et al., 2021). The comparisons between processing methods were done with a non-parametric Wilcoxon rank test. Secondly, the number of accepted epochs used to compute ERPs was compared using a non-parametric Wilcoxon rank test to assess the effectiveness of the processing in correcting artifacts.

All non-parametric paired Wilcoxon tests and Spearman rank correlation were performed using the Jamovi software (https://www.jamovi.org/, V.2.6.44.0). In the results section, we reported the Mean ± Standard Deviation for descriptive statistics. For Wilcoxon tests, we reported their coefficient (W), p-value associated and the Rank-biserial correlation coefficient for effect size (r_rb_).

## Results

### Section 1: Compare the output of each module between EEGPal, EEGLAB and Cartool

In this section, we compared the outputs of EEGpal, EEGLAB and Cartool for each processing module. This was for illustrative purposes (Figure 1, Figure 2).

### Section 2: Validation of EEGpal though the mirroring of ERP CORE processing

For both the EEGpal and the ERP CORE processing, the grand average across participants of the faces-cars subtraction yielded a clear negativity peak (N170) around 128 ms post stimulus onset (see Figure 3). The peak negativity indicates that amplitude was more negative for face stimuli than for car stimuli. Statistical comparison between EEGpal and ERP CORE outputs using a paired t-test at every time point, with an FDR correction for multiple comparisons, did not reveal any significant differences for the electrode PO8 over the whole ERP. For the analysis on the N170 peak, a non-parametric Wilcoxon rank test comparing the amplitude between EEGpal processing (mean=-5.51 ± 3.03 µV) and ERP CORE (mean=-5.8 ± 3.13 µV) showed no statistically significant difference (W=490, p=0.167, effect size r_rb_=0.256). A similar test done on the peak latency showed a small difference of 1.48 ms (EEGpal processing: mean=128.9 ± 15.5 ms; ERP CORE: mean=130 ± 14.8 ms) which was statistically significant (W=59, p=0.035*, effect size r_rb_=-0.489).

**Figure 3.**
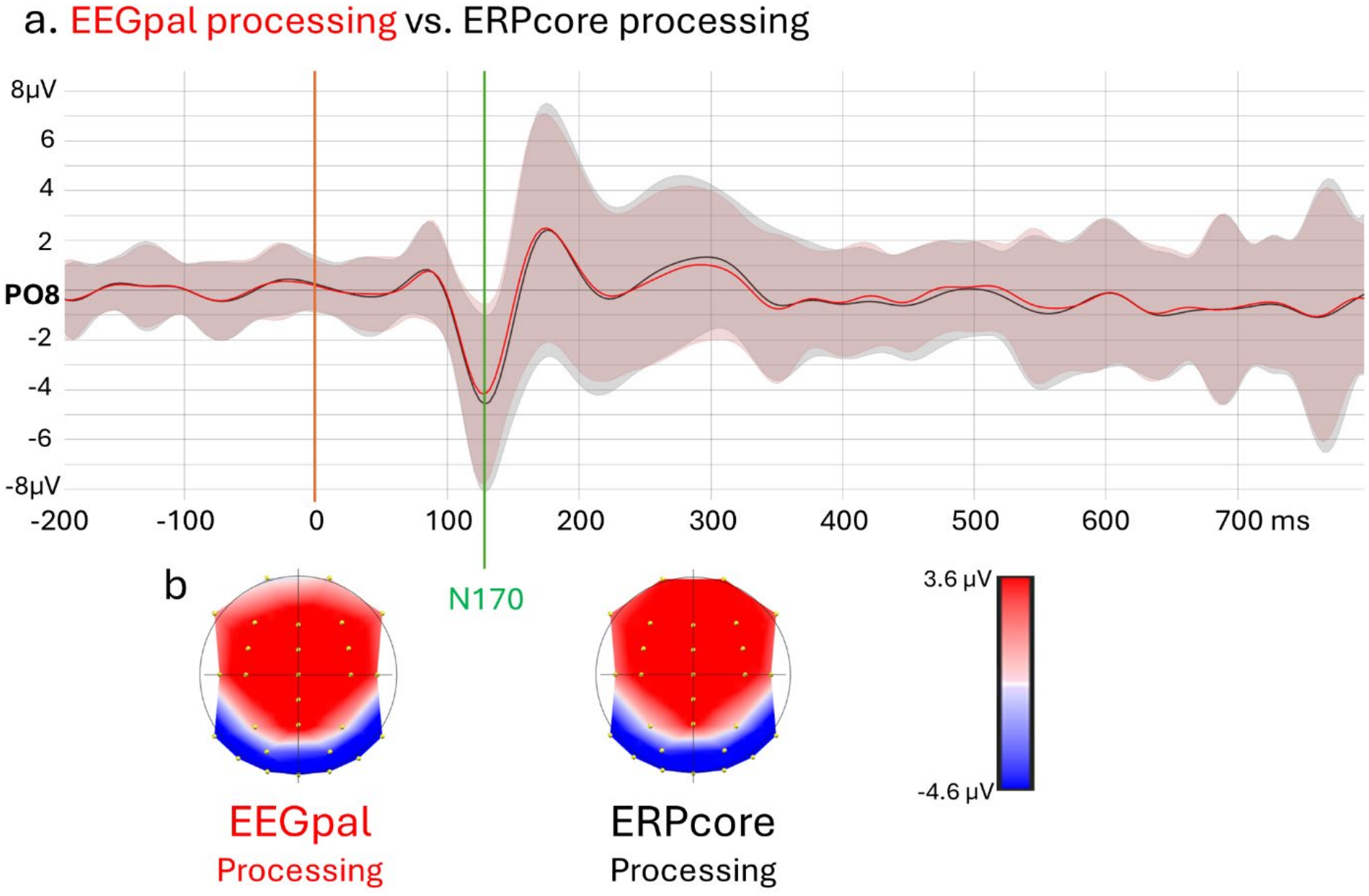
a. Comparison of the N170 results for EEGpal processing (in red) and ERP CORE processing (in black). The traces show the grand average for face-car stimuli for electrode PO8. The shaded area around this corresponds to the standard deviation of ERPs across participants. The orange vertical line indicates the ERPs’ origin (image displayed), and the green line indicates the position of the N170 negativity peak for both grand averages; b. Topographical representation at the 128 ms time point (corresponding to the N170 component)

In terms of processing quality, EEGpal yielded a smaller standard deviation (SD) over the baseline period. This difference was significant for the face stimuli and only a trend for the car stimuli. The number of accepted epochs was slightly higher for EEGpal than for ERP CORE processing, but this difference is not significant. All results were detailed in Table 4.

**Table 4:** Comparison of the processing quality between EEGpal processing vs. ERP CORE processing. SD = Standard Deviation, ERP = Event-Related Potential. *Statistically significant differences (p < 0.05).

| Noise level (SD over ERPs baseline) | Descriptive |  | Wilcoxon rank test |  |  |
|  | **EEGpal** processing | **ERP CORE** processing | W | p-value | Effect size (r<sub>rb</sub>) |
|---|---|---|---|---|---|
| Faces | 0.862 ± 0.341 µV | 0.937 ± 0.408 µV | 169 | 0.005* | -0.519 |
| Cars | 0.754 ± 0.258 µV | 0.799 ± 0.348 µV | 226 | 0.059 | -0.357 |
| % of accepted epochs<br>(used to compute ERP files) |  |  |  |  |  |
| Faces | 89 ± 15.8% | 86.3 ± 16.15% | 394 | 0.201 | 0.249 |
| Cars | 88 ± 9.28% | 85.2 ± 11.35% | 468 | 0.161* | 0.262 |

## Discussion

In this paper we presented the EEGpal toolbox, a tool for processing EEG data via a convenient graphical interface. Even if its code is based on established MATLAB and EEGLAB functions, such as those listed in the JOSS paper (XXXX), it was important to validate its output. To do so, we used a public dataset which, according to its authors, was intended for testing and optimizing processing pipelines using known ERP paradigms (Kappenman et al., 2021). Here, we focused on the face perception experiment that elicits the N170 response. First, we compared the EEGpal outputs for each processing step with the equivalent processing in two well-established software: EEGLAB (Delorme & Makeig, 2004) and Cartool (Brunet et al., 2011). Secondly, we compared the results computed by Kappenman et al. with the data processing performed using our tool. We conducted a pipeline very similar to that used by Kappenman et al. in order to validate the ERP results computed by EEGpal.

Comparing the outputs revealed consistent results across EEGpal, EEGLAB, and Cartool at each processing stage (Figure 1 and 2). The baseline difference observed during the filtering (Figure 1A) could be associated with the different implementations of the correction (*filtfit* of Signal Processing in EEGpal, *pop_eegfiltnew* in EEGLAB and an internal algorithm in Cartool). Similarly for *Interpolation* module of EEGpal, the small difference observed of the interpolated electrode could be explained by the difference in implementation of the Perrin et al. method (Perrin et al., 1989). The default EEGpal option used the *interpolate_perrinX*.*m*, which was written by Mike X Cohen (Cohen, 2014), while EEGLAB used the *pop_interp*.*m* script, which was developed by Arnaud Delorme (Delorme & Makeig, 2004). The important point is that the three outputs were similar and highly correlated. It is worth noting that EEGpal users can work with the same functions as EEGLAB in the *Filtering+* and *Interpolation* modules. In this case, the EEGpal outputs will perfectly match with the EEGLAB outputs. Regarding to the ICA output, the slight discrepancy between EEGpal and EEGLAB was due to the inherent variability in convergence of the *runica* algorithm across runs (Groppe et al., 2009; Himberg et al., 2004). Otherwise, the output results of EEGpal, when using *GEDAI, rereferencing* and *Epoching*/Averaging, almost perfectly match those of the other software. The significant and highly correlated outputs at every stage confirmed that the EEGpal software provides results equivalent those of the well-established EEGLAB or Cartool software.

The main result of this article is that EEGpal processing alternatives produced similar results to those presented in the ERP CORE paper (Kappenman et al., 2021). The two processes yielded similar N170 peak amplitude and latency. However, a small but statistically significant difference in peak latency was observed (1.48ms). However, this difference is smaller than one time point (1/256 Hz= 3.9 ms). Taken together, it demonstrates that the results computed by EEGpal are valid and comparable to a published processing pipeline.

In addition, we investigated two indices of processing quality: the remaining noise, computed as the standard deviation (SD) over the baseline period (-200 to 0 ms), when no task-related effects were expected; and the number of epochs used to compute the ERPs. The estimated noise during the baseline period was significantly lower in EEGpal processing for the face stimuli and a trend for the car stimuli. This confirmed that the results of EEGpal processing had comparable or even better noise reduction than the original ERP CORE processing. Additionally, the number of accepted epochs to create an ERP was similar for the two methods. Taken together, these results suggest that EEGpal processing provides data of a similar quality to that in the original ERP CORE paper (Kappenman et al., 2021).

### Limitations and Future Work

The validation presented in this paper was based on a single EEG result (the N170 component), which had a large effect size and a limited scope of analysis. This could increase the risk of false negative (Groppe et al., 2011). However, the purpose of this validation was to reproduce the analysis conducted by Kappenman et al. (Kappenman et al., 2021), which focused on several specific EEG compounds. Due to time and space limitations, we chose to focus only on the N170.

Regarding the EEGpal toolbox itself, it does not include a visualization module of EEG trace results. However, the authors considered that this functionality is adequately managed by Cartool (https://github.com/DenisBrunet/Cartool), which is a free software that works on the Windows system. EEGpal produces files that can easily be opened in Cartool using a simple drag-and-drop. In addition, EEGpal requires the proprietary MATLAB software to run, with optional MathWorks add-on depending on functionalities used (see the README file of the GitHub repository for more details). To improve the accessibility of our toolbox, we are planning to compile a standalone version using the MATLAB compiler in the future.

EEGpal also includes a full copy of EEGLAB, to facilitate upgrading of the associated tools, but implies that no other EEGLAB folder should be mapped in Matlab at the same time. In the future, additional features will be added, including support for additional electrophysiology file formats and a standalone version. Users can address requests directly to the authors via email or in the Issues section of the GitHub repository (https://github.com/DePrettoM/EEGpal/issues). The authors will regularly upgrade the EEGLAB tools used by EEGpal and validate them to avoid conflicts or errors.

Finally, EEGpal integrates the Clean_rawdata plugin in the *Filtering+* module which includes an automatic bad channel detection. This was not tested in the current paper. In fact, the authors do not recommend automatically interpolating the channels identified because its detection is very conservative. It is therefore recommended that you check the signal manually. For a suggested channel inspection strategy, please refer to the FAQ section of the *Interpolation* module PDF manual. It remains the responsibility of the researchers to understand the nature of the processes applied and to make sure that the resulting signal is biologically and scientifically meaningful. In this respect, the authors cannot stress enough the importance of visualizing the data at each step.

## Conclusion

The EEGpal toolbox has been designed primarily to provide a user-friendly GUI for efficiently processing large EEG data sets and computing basic EEG analysis, without the need for coding skills. It integrates classical processing algorithms as well as state-of-the-art denoising tools. It relies primarily on well-established EEG data processing algorithms, including functions from the EEGLAB software, which has been used in thousands of EEG publications.

This paper successfully validates EEGpal outputs by comparing with the processing from a public database (Kappenman et al., 2021). Reproducing a similar processing pipeline produced equivalent results. Finally, EEGpal has been used in several peer reviewed articles (De Pretto et al., 2021; Lozzi et al., 2026; Peier et al., 2023; Stoffel, Mouthon, Pelentritou, et al., 2026; Stoffel, Mouthon, Yang, et al., 2026).

## Software availability

EEGpal is a source-available MATLAB toolbox released EEGpal under the BSD 2-Clause License. The full source code is available at https://github.com/DePrettoM/EEGpal and the latest release on https://doi.org/10.5281/zenodo.14794980. Tutorial videos are available on https://www.youtube.com/@EEGpal_Tuto and written manuals are available in the ‘Manuels’ folder of the repository. The analysis presented in this article was conducted using EEGpal v2.2 which included the EEGLAB v2026.1.0 as well as the plugins ICLabel v1.7, GEDAI v1.7 and standalone Cartool v5.05.00. The original ERP CORE dataset used in this paper are available at https://doi.org/10.18115/D5JW4R. The analyzed data and all the intermediate steps are available on this repository: https://zenodo.org/records/21248919.

## Research funding

This research did not receive funding.

## Acknowledgments

We would like to thank the University of Fribourg for providing the conditions necessary for the development of this tool. We also thank Prof. Lucas Spierer for his advice as well as Denis Brunet for his work on the Cartool software.

